# Borrowing Structure: Transplanting MSA-Encoded Structural Information in AlphaFold 3

**DOI:** 10.64898/2026.12.07.772126

**Authors:** Jonathan Feldman, Jennifer Luo, Jeffrey Skolnick

## Abstract

Can AlphaFold 3 fold one protein using the evolutionary history of another? We previously showed that AlphaFold 3 reads from a multiple sequence alignment (MSA) a description of structure rather than evolutionary history alone. Here we exploit this finding by transplanting the alignment of a structurally similar but sequentially dissimilar protein onto a target, identifying both the donor and the residue correspondence from the target’s sequence alone. Across a cohort of 351 proteins released after AlphaFold 3’s training cutoff, 346 of which found a donor, transplantation raises the median TM-score from 0.372 without an alignment to 0.707, compared with 0.871 using the native alignment. The success of transplantation depends principally on the structural similarity to the donor, rather than the depth of the target’s own alignment. Supplying the donor’s coordinates in place of its alignment achieves nearly identical accuracy, further evidencing that the model recognizes a structural description from the MSA. Designed proteins fold accurately without any alignment, and natural orphan proteins benefit little from transplantation. Remarkably, some proteins are predicted more accurately with a borrowed alignment than with their own, and the model’s confidence can identify many of these cases. Ultimately, an alignment need not belong to a protein to help fold it, as the structural information AlphaFold 3 reads from an MSA can be borrowed from another protein.

## 1 Introduction

In our previous work [1], we showed that AlphaFold 3 reads from the multiple sequence alignment (MSA) a coherent description of a protein’s global structure. From this description, the model can resolve the tertiary structure of a protein after only the first few layers of the Pairformer. Without the MSA, AlphaFold 3 often fails to determine the global structure altogether, even after the complete forward pass and ten recycling steps [1, 2, 3].

In the same study, we showed that, because AlphaFold 3 reads structure directly from the MSA, the MSA of a sequence-dissimilar but structurally similar protein can be transplanted onto a target and recover much of the accuracy the target attains with its own MSA [1]. Mechanically, transplantation writes the rows of a donor’s alignment onto the target’s residues through a residue-to-residue correspondence between the two proteins, which we call the register. Every position without a counterpart is gapped, and the target’s own sequence remains the query. Conceptually, the donor protein’s alignment does not carry the target protein’s evolutionary history, instead carrying only a description of the global fold that the two proteins share. The fact that this shared information would be sufficient to recover a global fold was not at all expected, and it is currently the strongest evidence we have that AlphaFold 3 treats the MSA as a source of structural information rather than of sequence homology alone [1, 4, 5].

The reliance of AlphaFold 3 on the MSA raises two questions. The first is whether the structural information it reads from an alignment can be supplied by means other than the evolutionary history of the query. The second is why some proteins depend so heavily on this information while others can be folded from their sequences alone. MSA transplantation provides a means of investigating both questions, while also offering a means of improving predictions for proteins with poor or absent alignments. MSA-free predictors exist [6, 7], but they are generally much less accurate than AlphaFold, and newer versions such as ESMFold2 still use MSAs for their best predictions [8, 9, 10].

The transplantation phenomenon we identified suggests a route worth testing. If a structurally similar donor with a deep alignment can be found, its MSA can be provided in place of the one the target lacks. In our previous study, the aforementioned register was provided by direct alignment of experimental PDB structures with TM-align [11, 12], which, though performant, are unavailable a priori for the very proteins that would most benefit from improved structural predictions. This was a proof of principle study rather than a procedure with practical utility. Thus, if the approach is to be used in genuine structure prediction, where the fold of the target protein is unknown, the register must be predicted from sequence alone. Fortunately, Foldseek [13] provides a way to do this, as it can search and align proteins using the 3Di structural alphabet, and the ProstT5 [14] model can predict a protein’s 3Di string directly from its amino acid sequence. Together, Foldseek and ProstT5 allow a query with no known structure and no useful MSA to be matched against a database of donors with MSAs and aligned to them (Figure 1).

**Figure 1:**
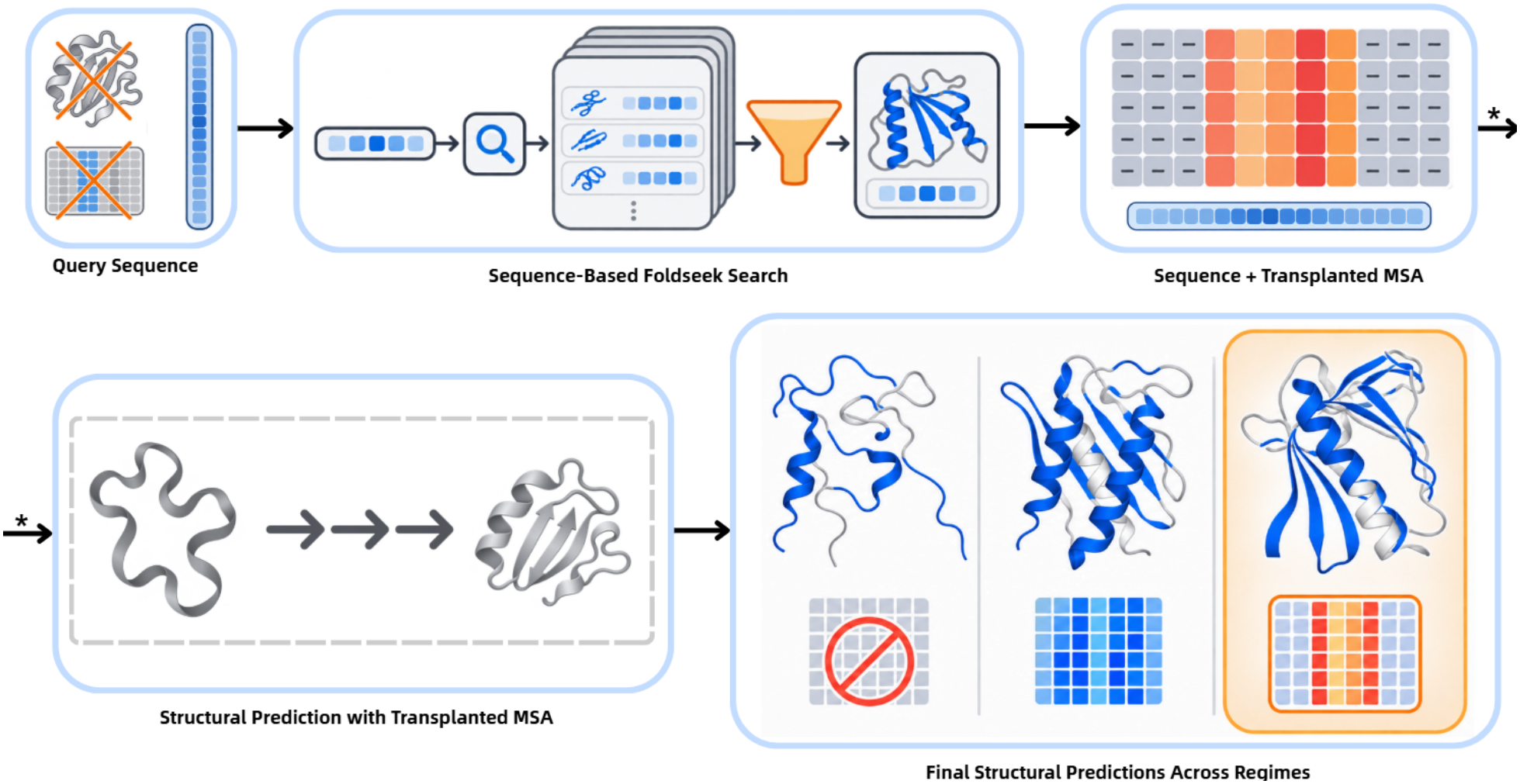
Transplanting an alignment from a structurally similar donor, knowing only the target’s sequence. A target with no known structure has only its sequence available and is therefore represented by that sequence alone (top left). ProstT5 turns the sequence into a string over Foldseek’s twenty-state 3Di structural alphabet, which is the step the first arrow represents. That string is then searched against the 3Di strings computed from the hundreds of thousands of predicted structures in the Swiss-Prot database, and candidates sharing more than 20% sequence identity with the target over the residues Foldseek aligns are discarded (funnel), so that no column is copied from a sequence closely related to the target at that position. The best remaining structural alignment, as predicted by Foldseek, supplies both the donor MSA and the register—the residue-to-residue correspondence between the two proteins. The donor’s own alignment is then written onto the target through that register, every column without a counterpart is gapped, and the result is given to AlphaFold 3 along with the original query sequence. We compare four conditions for every target: no alignment, the target’s own MSA, a transplanted MSA from the best donor Foldseek could identify, and that same donor supplied to AlphaFold 3 as a structural template with no MSA at all; the last is introduced in Section 6 and is not shown here. The structures shown are illustrative and do not depict a particular target.

In this study, we investigate the extent to which structural information can be transferred between proteins through their MSAs, when AlphaFold 3 depends on that information, and whether a borrowed alignment can improve upon a protein’s own. We first reproduce the transplantation effect with sequence-only registers on 351 proteins deposited after AlphaFold 3’s training cutoff and sharing less than 40% sequence identity with any earlier PDB entry. We show that the way sequence identity between target and donor is measured governs the amount of benefit provided by a transplant. Measuring sequence identity over the residues the transplant actually writes keeps donors that a global re-alignment of the two full sequences would discard, and recovers more than twice as much of the distance to a protein’s own alignment. Stacking a second donor beneath the first, by contrast, adds little. We then examine how natural proteins and *de novo* designed proteins differ in their dependence on the MSA, comparing designed proteins with natural proteins of similar folds to ask how far predictive accuracy rests on familiarity with a structure, as against the information carried by an individual sequence. We also examine viral proteins, for which shallow alignments are common. We then ask whether AlphaFold 3’s own confidence allows us to identify cases in which a borrowed alignment, or no alignment at all, is preferable to a protein’s own. Finally, we supply the same donor to the model as a structural template rather than as an alignment, and find the two routes to be very nearly equivalent. Though not every protein benefits, transplantation can substantially improve individual structural predictions. We conclude by considering what these results tell us about how AlphaFold 3 uses evolutionary information.

## 2 MSA transplantation from sequence alone

In our previous study, transplantation was performed between 47 SABmark [15] protein pairs that are structurally homologous yet sequentially dissimilar, with the register provided by the alignment of their experimental structures. To extend the method to proteins of unknown structure, we must identify both the donor and the register without knowledge of the target structure.

Searching structural space from sequence alone requires two tools. The first is Foldseek, which represents a structure as a string [13]. Each residue is assigned one of twenty discrete 3Di states, chosen according to the geometry of its nearest spatial neighbors. A structure therefore becomes a sequence over a twenty-letter alphabet, and structural search becomes sequence search, which is far cheaper. The second is ProstT5, which removes the need for a structure at all [14]. ProstT5 is a protein language model fine-tuned to translate an amino-acid sequence directly into its 3Di string. On our benchmark, it recovers the correct state for 0.667 of residues, against 0.05 expected by chance over twenty states.

Together, these two tools make retrieval possible without any known structure. We first predict the target’s 3Di string from its sequence, search that string against 3Di strings computed from real structures, and take the register—the residue-to-residue correspondence between target and donor—from the resulting alignment. The full procedure is given in Methods and summarized in Figure 1.

To this end, we collected 351 proteins released after the training cutoff for AlphaFold 3, each dissimilar in sequence to everything in the pre-cutoff PDB and each representing a distinct fold, so that no two targets are structurally redundant with one another. The cohort was not selected for evolutionary orphanhood, and most of its members are not orphans, though as we show below a minority qualify by direct measure. Their alignment depths cover an enormous range— across the 351, a median of 1,009 sequences, with 31 targets at ten or fewer and 95 at a hundred or fewer, against a maximum of 19,714—though, as we show below, most of the shallowest are designed rather than natural proteins.

Succinctly, we treat these 351 proteins as though they had no alignment of their own, withholding their native MSAs and identifying donors from sequence alone. We require at most 20% sequence identity between target and donor over the residues Foldseek aligns, which are precisely the residues whose columns a transplant writes, so that no column is copied from a sequence closely related to the target at that position. We select the best predicted structural alignment, ranked by Foldseek’s own alignment score, and generate the donor MSA using AlphaFold 3’s data pipeline. Neither the fraction of the target that the alignment covers nor any property of the donor’s own alignment enters this choice, so the register coverage we report below is a consequence of donor selection rather than a criterion of it. The full procedure is given in Methods.

How identity is measured turns out to matter quite a bit, and we return to it at the end of this section. Briefly, one may compute it over the aligned region alone, as we do here, or by globally re-aligning the two full sequences. The first measures homology where the transplant acts; the second measures it everywhere, including over stretches that are never used.

For these 351 proteins, which are monomers, we use the Swiss-Prot database as the reference structural database, comprising about 600,000 predicted structures [16]. Swiss-Prot provides a large set of potential donors with deep alignments. Indeed, of the 351 proteins, 346 found an admissible donor protein such that there is a predicted structural alignment and sequence identity over the aligned residues of at most 20%, and the donors’ own full alignments have a median depth of 9,902 sequences. Their registers cover a median of 0.799 of the target’s length.

Among these 346 proteins (Figure 2A), those predicted without an MSA had a median TM-score of 0.372 against their experimental structures—well below the 0.5 threshold conventionally taken to indicate the same fold [12, 17, 18, 19]. Using the transplanted donor MSA, the median TM-score rose to 0.707, with the median under each protein’s own alignment being 0.871. So the median protein recovers roughly three quarters of the distance between having no alignment at all and having its own. We call this fraction the recovery score, computed per protein as the transplant TM-score minus the no-MSA TM-score, divided by the native-MSA TM-score minus the no-MSA TM-score. A score of zero means the transplant achieved nothing, while a score of one means it matched the protein’s own alignment. This ratio becomes unstable when a protein gains little from its own alignment, as the denominator approaches zero, so we compute it only for proteins whose own alignment is worth more than 0.05 TM to them, and report TM-scores directly where this matters. The median recovery score is 0.744, taken over the 291 of the 346 that pass this filter, as shown in Figure 2B. The gain is largest where it is most needed: when one restricts to the 253 of the 346 that AlphaFold 3 cannot fold without an alignment, the transplant moves their median TM-score from 0.313 to 0.665 against 0.871 under the native alignment, for a recovery score of 0.786 over the 246 of them that pass the filter, with 226 of the 253 improving (*p* = 3.0 *×* 10*^−^*^39^).

**Figure 2:**
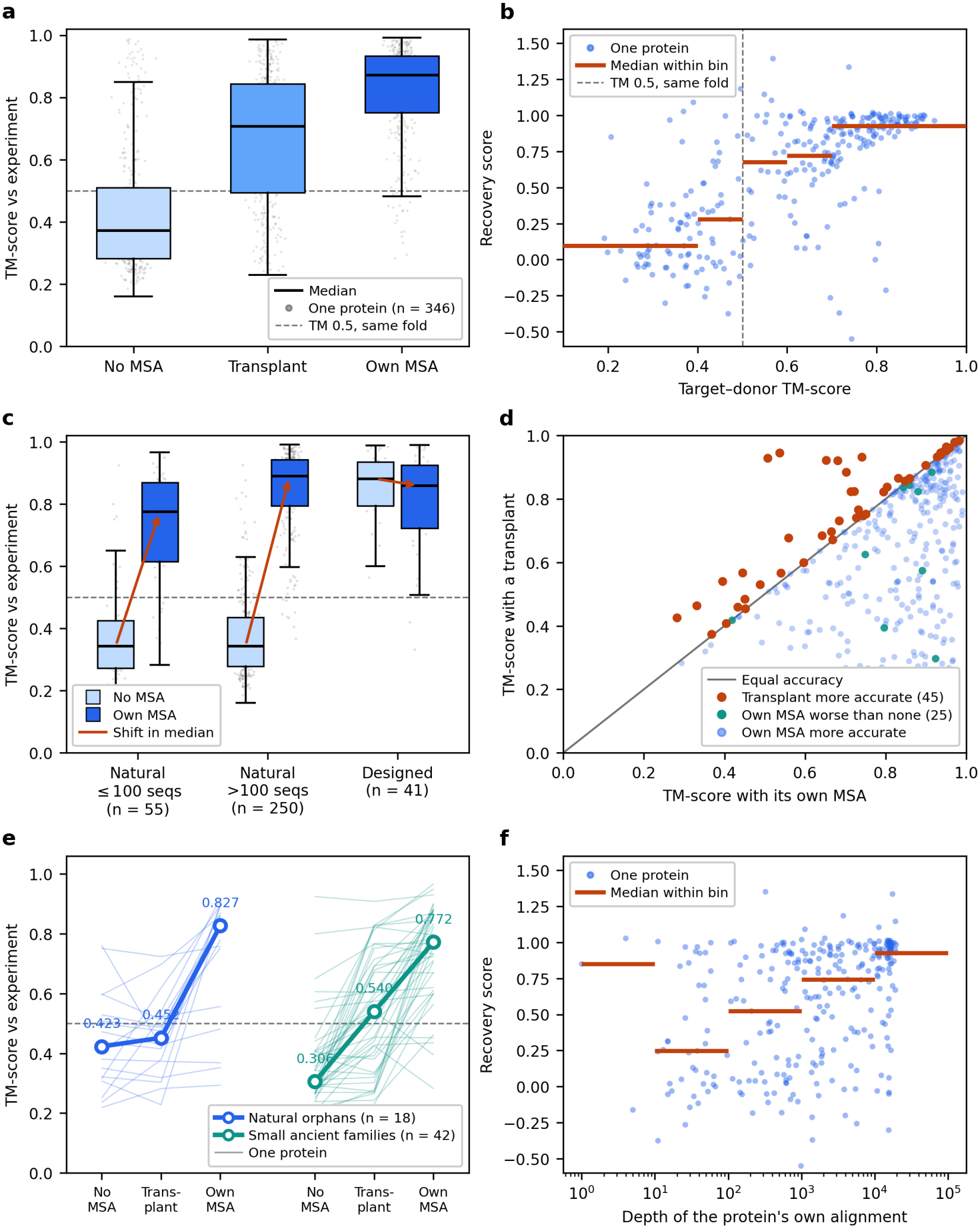
MSA transplantation across the 351-protein cohort. All panels concern the 346 targets for which Foldseek identified an admissible donor. **(a)** TM-scores without an MSA (median 0.372), with a transplanted MSA (0.707), and with the native MSA (0.871). The dashed line marks TM = 0.5. **(b)** Recovery, defined as the fraction of the distance between no-MSA and native-MSA accuracy recovered by transplantation, against donor similarity measured post hoc by TM-align. Horizontal bars mark bin medians: 0.095, 0.280, 0.678, 0.721, and 0.928. Recovery is defined for the 291 targets whose native MSA improves TM-score by more than 0.05. **(c)** Prediction accuracy without (pale) and with (dark) the native MSA, stratified by protein origin and MSA depth. Median TM-scores increase from 0.343 to 0.777 and 0.890 for natural proteins with shallow and deep MSAs, respectively, but decrease from 0.881 to 0.859 for the 41 designed proteins. **(d)** Native versus transplanted MSA accuracy. The 45 targets above the diagonal benefit from replacing their native MSA. Teal marks the 25 targets whose native MSA reduces accuracy relative to no MSA. **(e)** TM-scores across the three conditions in (a) for 18 natural orphans (medians 0.423, 0.452, 0.827) and 42 proteins from small, taxonomically broad families (0.306, 0.540, 0.772). Thin lines represent individual proteins and heavy lines group medians. **(f)** Recovery against native MSA depth. Controlling for donor similarity and register coverage, depth has a partial correlation of 0.099 (*p* = 0.09), while donor similarity retains 0.461.

MSA transplantation from sequence-informed alignment alone led to a better structural prediction for 282 of the 346 proteins (*p* = 2.2 *×* 10*^−^*^40^), and those that did not improve were generally little changed. A natural concern is that these gains reflect sequences shared between the target’s and donor’s alignments rather than shared structure. The data argues against this, as, for 295 of the 346 proteins, the target and donor share zero sequences within their respective MSAs, showing that sequence dissimilarity leads to alignment divergence, as expected. For the 51 with non-zero overlap, the shared sequences never exceed 1.74% of the smaller alignment.

Having established that transplantation works in aggregate, we next ask what determines whether it works for a given protein. Our results show that the answer is how much of its fold the donor actually shares with the target. We can measure this after the fact by aligning each target’s experimental structure to its donor’s predicted structure from the AlphaFold Database (AFDB) with TM-align [20]. This is a diagnostic only, as it uses the very structure we are trying to predict and never entered the choice of donor. The verification succeeded for all 346 pairs. Their median target–donor TM-score is 0.607, and 210 of the 346 have a donor that reaches a TM-score of 0.5.

The benefit of transplantation, as measured by the recovery score, rises steadily with this value (Spearman *ρ* = 0.652, *p* = 1.2 *×* 10*^−^*^36^, computed over the 291 targets for which a recovery score is defined; Figure 2B). For the 61 targets whose donor reaches a TM-score below 0.4, the median recovery score is only 0.095. The median recovery score is 0.721 for the 50 with donors between 0.6 and 0.7, and 0.928 for the 117 with donors at 0.7 or above; within that top group a transplant raises the median TM-score from 0.343 without an alignment to 0.841.

Two other quantities might also account for this correlation: the fraction of the target structurally covered by the donor, and the depth of the target’s own alignment. Controlling for all three together, the partial correlation between the recovery score and donor TM-score remains 0.461 (*p* = 9.4 *×* 10*^−^*^17^). Neither register coverage (0.094, *p* = 0.11) nor the depth of the target’s own alignment (0.099, *p* = 0.09) contributes anything independently. A borrowed alignment, therefore, helps in proportion to how well the donor shares the target’s shape, and little else about the pairing appears to matter. Whether the target needs an MSA in the first place is a separate question, which we take up next.

A transplant does not only stand in for an alignment a protein lacks. It sometimes beats one the protein already has. For 45 of the 346 targets the transplanted donor MSA gave a better model than the target’s own alignment did. Part of this is the native alignment failing outright: 25 of the 346 are predicted worse with their own MSA than with no MSA at all, and a transplant repairs 9 of them. Twenty-one of those 25 are designed proteins, whose alignments hold only a handful of unrelated sequences, and we take them up in Section 3. The rest are natural, and for some of them the borrowed alignment simply wins, even though their own alignment works well. Rv3400 of *Mycobacterium tuberculosis* reaches 0.714 with its own alignment and 0.823 with a borrowed one, and MrtR 0.685 and 0.731 (Figure 2D). We examine whether AlphaFold 3 can identify such cases in Section 5.

### 2.1 Choosing the donor

As we noted above, the sequence identity shared between target and donor may be measured over the aligned region or over the full sequences. This choice is consequential, as screening donors by a global re-alignment of the two full sequences, as one might naturally do, discards a great many of Foldseek’s best structural matches, and the transplant suffers for it. Indeed, over the 279 filter-passing targets for which both criteria yield a donor, recovery falls from 0.785 to 0.342 and the median TM-score from 0.704 to 0.543, with the aligned-residue criterion better for 211 of the 279 (*p* = 1.5 *×* 10*^−^*^21^). The two sequence identity criteria agree on the donor for only 25 of the 315 targets for which both have one.

The global identity filter does not provide structurally worse donors, strictly speaking—the two donor sets share the target’s fold equally well, at a median TM-score of 0.630 against 0.631 over the 315 targets—but it does provide donors that align over less of it, the register covering 0.708 of the target under the global criterion against 0.799 under the aligned-residue one. A longer alignment raises global identity, sometimes spuriously, simply by having more residues to match, so screening on it systematically discards the donors that have most to give. A single donor can, in any case, only cover the part of the target whose shape it shares, which is a real limit for targets built of several domains, as a donor matching one domain leaves the rest of the register empty.

Finally, we asked whether a second donor adds anything. Taking the next-best admissible hit from the same search and stacking its alignment beneath the first widens the register from a median 0.799 of the target to 0.876 and roughly doubles the rows transplanted, and yet it changes nothing: across the 291 targets, two donors recover a median 0.746 of the gap against 0.744 for one, better in 142 of them, with a median paired difference of 0.000 (*p* = 0.72). The second donor is not inert so much as directionless, moving individual targets by as much as +0.36 and as little as *−*0.30 TM about a mean of +0.007. Whatever the model takes from a borrowed alignment, it appears to take from the first one that shares the fold.

Critically, when a register fails, that does not immediately imply it is a short one. For every target–donor pair, we measured how many residues could be structurally aligned at all by aligning the target’s experimental structure to the donor’s database structure with TM-align, and compared that alignment with the register Foldseek produced.

The Foldseek predicted register is not the shorter of the two, as it covers a median 0.799 of the target against 0.720 for TM-align, capturing 0.905 of the residues TM-align can align, and that fraction barely moves with donor quality. Nor are the failing registers fragmented, averaging 6.5 unbroken blocks per hundred pairs against 12.3 for the true correspondence.

What varies is whether the pairings are correct. Agreement with the TM-align correspondence rises from a median of exactly zero, for the 83 targets whose donor falls below a 0.4 TM-score, to 0.800 for the 123 at a TM-score of 0.7 or above, while the fraction of pairs assigning a residue TM-align cannot align falls from 0.391 to 0.030. Thus, a predicted register fails by extending a long, smooth alignment over residues with no actual counterpart. This also helps to explain why a second donor provides little assistance—the median number of new residues provided by a second donor is 8.5.

### 2.2 Which proteins depend on their alignment

Alignment depth appears at first to predict how much a protein needs an MSA, since across the 341 targets that hold one at all, depth is negatively correlated with how well AlphaFold 3 folds the protein without it (*ρ* = *−*0.328, *p* = 5.1 *×* 10*^−^*^10^). That correlation, however, is almost entirely a consequence of the designed proteins in the dataset. Forty-one of the 351 targets are *de novo* designs (see Methods), and they carry both the shallowest alignments in the cohort, a median of 7 sequences against 1,574 for the natural targets, and the most accurate predictions without one, at a median TM-score of 0.881. Setting them aside leaves 305 natural targets, among which the correlation all but disappears (*ρ* = *−*0.112, *p* = 0.05), as the 55 proteins with a hundred sequences or fewer in their alignment fold as well without an alignment as the 250 deeper ones, both at a median TM-score of 0.343 (Figure 2C). Among natural proteins, a shallow alignment does not mean the protein can do without one.

What actually predicts the necessity of an alignment is, instead, the shape of the protein. The natural targets AlphaFold 3 folds well without an alignment are the short, helical ones with few contacts between residues far apart in sequence, which we showed previously to be the easy case [1], while those that need an alignment are longer and richer in beta structure.

Depth is in any case a crude measure of whether a protein has evolutionary antecedents, since it counts near-identical sequences separately and says nothing about where they come from. We therefore counted, for every target, its hits to other proteins in UniProt and the lowest taxonomic rank containing 90% of them, which separates two kinds of protein that depth alone conflates. We call a target an orphan when it has no detectable relatives at all, or when at least 90% of its detectable relatives fall within a single genus, following the usual definition [21, 22, 23], and we distinguish these from small but ancient families, whose alignments are shallow yet span several phyla. Among the natural targets with a donor, 18 are orphans and 42 belong to small families. Orphanhood in this sense means no relatives we can detect rather than none in existence, since short or rapidly evolving sequences can lose their homology signal entirely [24, 25]; several of ours are secreted effectors, surface antigens and anti-CRISPR proteins under diversifying selection.

Both groups gain a great deal from their own alignments, but they respond to a transplant quite differently (Figure 2E). The 18 orphans reach a median TM-score of 0.423 without an alignment and 0.827 with their own, and a transplant gives them nothing, moving the median only to 0.452 for a median per-protein change of *−*0.021 TM and improving 6 of the 18 (*p* = 1.0). The 42 small-family proteins begin lower, at 0.306 without an alignment against 0.772 with their own, and yet a transplant covers a useful part of that distance, raising their median to 0.540 for a per-protein gain of 0.123 TM and improving 35 of them (*p* = 2.1 *×* 10*^−^*^8^). What a borrowed alignment is worth therefore tracks the breadth of a protein’s detectable homology rather than the depth of its alignment.

Removing the designed proteins leaves the overall result unchanged: the 305 natural targets move from a median TM-score of 0.343 without an alignment to 0.691 with a transplanted one, a per-protein gain of 0.270 TM improving 263 of them (*p* = 3.2 *×* 10*^−^*^43^), against 0.372 to 0.707 for all 346 (Figure 2A). We turn to the designed proteins themselves in the next section.

## 3 Designed sequences encode their own folds

Many *de novo* designed proteins have few evolutionary antecedents, are sequentially dissimilar from any known protein, and are often assumed to be structurally novel as well. They allow us to examine two sources of predictive accuracy that are ordinarily confounded: the model’s familiarity with a fold, and the information a single sequence carries about it.

We collected a dataset of 94 *de novo* proteins from the PDB with resolved experimental structures, 33 of which also appear in the 351-protein cohort above, accounting for 33 of the 41 designed proteins set aside there (see Methods). These proteins natively have a median MSA depth of eight rows, with 35 of the 94 at or below five rows and ten having none at all, indicating that they are practically orphaned.

We use the same method as above to locate structural homologues, save that donors here were screened by a global re-alignment of the two full sequences rather than over the aligned region. Of the 94 designs, 83 found an admissible donor in Swiss-Prot at or below 20% sequence identity, at a median target–donor TM-score of 0.605, with 70% of these 83 donors sharing the fold at TM 0.5 or better. The eleven that found no donor are mostly very short, with six being disulfide-directed multicyclic peptides of 35 residues or fewer, which are too small for a predicted 3Di alignment to anchor anywhere. Even without an MSA, however, AlphaFold 3 achieves a median TM-score of 0.858 across all 94 (Figure 3A). Among the 83 for which a donor was found, transplantation raises the median TM-score only from 0.863 to 0.873, a difference that is not significant (*p* = 0.59, better than no alignment at all in 46 of the 82 whose prediction changed). In the 351-protein cohort, the size of the improvement scaled with how much fold the donor shared with the target. Here that relationship disappears entirely: how good a donor is does not predict how much it helps (*ρ* = 0.026, *p* = 0.83). That last figure is also why the choice of screening criterion is immaterial for this dataset. The aligned-region criterion earns its keep in the cohort by admitting donors that share more of the target’s fold, and a population in which donor quality predicts nothing has nothing to gain from a better donor.

**Figure 3:**
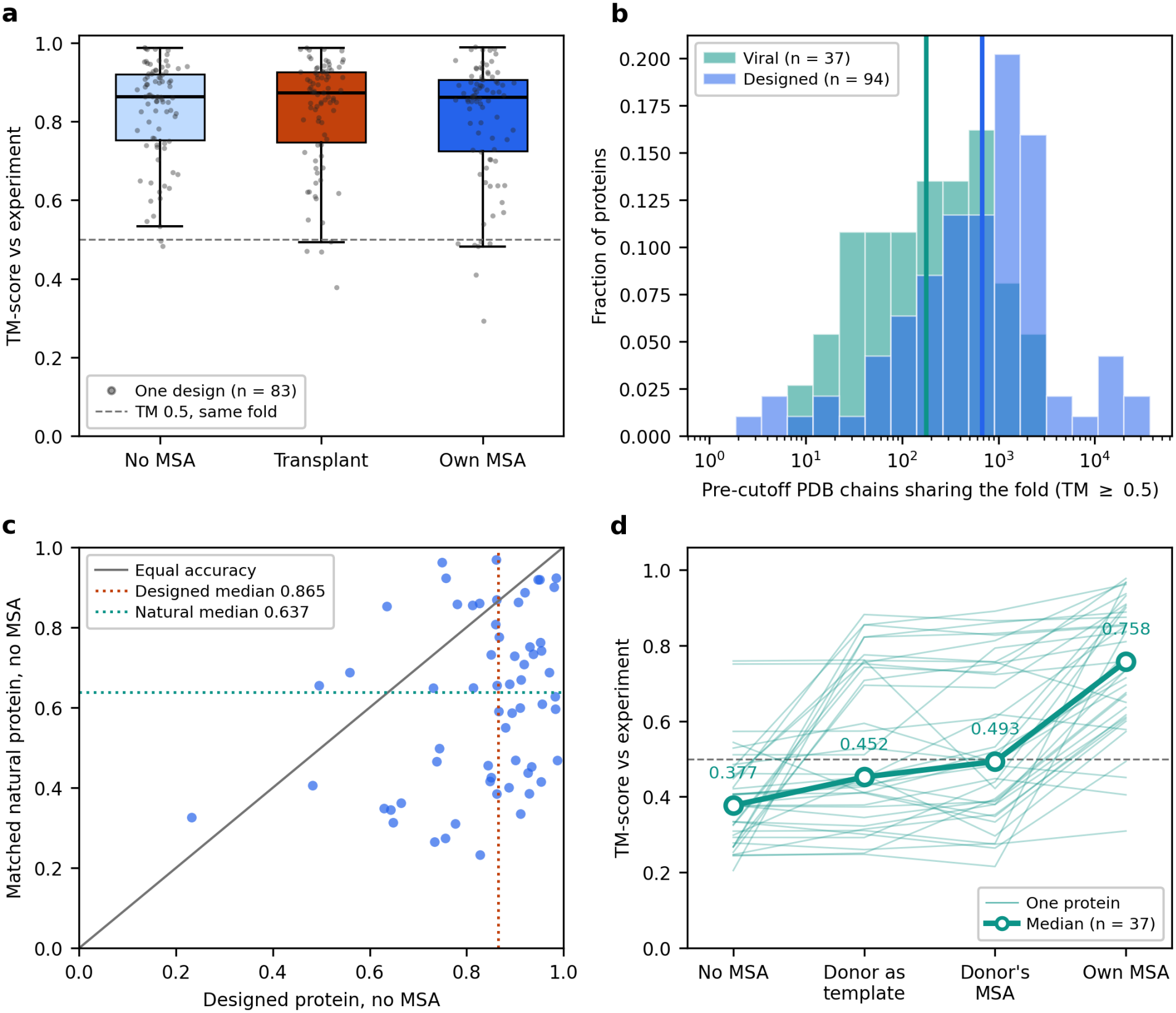
Alignment dependence in designed and viral proteins. **(a)** TM-scores for the 83 of 94 *de novo* designed proteins that found a donor, without an MSA (median 0.863), with a transplanted MSA (0.873), and with the native MSA (0.862). Transplantation does not significantly improve accuracy over the no-MSA condition (*p* = 0.59). **(b)** Number of structurally similar chains (TM-score *≥* 0.5) released before the AlphaFold 3 training cutoff, measured with TM-align against a pre-cutoff subset of Foldseek’s PDB database. Vertical lines mark the medians: 684 for designed proteins and 178 for viral proteins. **(c)** Alignment-free prediction accuracy for 62 pairs of designed proteins and their closest pre-cutoff natural structural counterparts (median fold similarity 0.845). The designs reach a median TM-score of 0.865 and their natural counterparts 0.637, with the design predicted more accurately in 51 of the 62 pairs (*p* = 1.3 *×* 10*^−^*^8^). **(d)** TM-scores for the 37 viral proteins without an MSA (median 0.377), with donor coordinates supplied as a template (0.452), with a transplanted Swiss-Prot MSA (0.493), and with the native MSA (0.758). Both transplantation (*p* = 9.4 *×* 10*^−^*^4^) and templating (*p* = 3.4 *×* 10*^−^*^4^) improve upon the no-MSA condition. Thin lines represent individual proteins and heavy lines the medians.

Two explanations for the high accuracy of the MSA-free predictions are possible. Designed proteins may be easy to fold because their sequences are idealized, or because their folds are already familiar to the model from the PDB.

We first asked whether these proteins are structurally novel at all. To this end, we restricted Foldseek’s prebuilt PDB database to the chains that were released on or before the training cutoff of AlphaFold 3 and aligned every designed protein against it with TM-align (see Methods). A best match was recorded for 93 of the 94 designs, and 90 of those 93 have a pre-cutoff structural neighbor with a TM-score of 0.5 or better, with a median best match of 0.814, with 50 designs above 0.8 and 18 above 0.9, at a median sequence identity of 7% and never more than 25%. The median design has 684 such pre-cutoff neighbors above the fold threshold, against 178 for the 37 viral proteins we examine below (Figure 3B). Their sequences are new; their shapes are not.

To ask whether familiarity with a fold accounts for the accuracy with which AlphaFold 3 predicts these proteins, we undertook a matched comparison (Figure 3C). For each design, we found its single best pre-cutoff natural structural partner with a TM-score of 0.7 or better, which gave 62 pairs at a median fold similarity of 0.845, and folded these 61 distinct natural partners with no MSA. (There are 61 partners because one natural protein is the best structural partner for two designs.) Within each pair, the fold is largely held constant, and with it much of the familiarity of that fold to the model. We can thereby examine the difference between designed and evolved sequences of similar folds. With the folds matched, the designed proteins reach a median TM-score of 0.865 without an alignment, while their natural counterparts reach 0.637, a difference of 0.228, with the designed protein better in 51 of the 62 pairs (*p* = 1.3 *×* 10*^−^*^8^; Figure 3C).

Most protein design protocols use sequence-design tools such as ProteinMPNN [26, 27, 28] to ensure that the sequence best encodes the designed structure. Such a protein is built to fold into one particular conformation and is subject to no other selective pressure, which makes it something of a caricature of folding, while natural sequences answer to many pressures besides folding. This does not appear to depend on the design pipeline. Among the 29 of the 94 designs whose source publications name a method, median no-MSA accuracy is 0.95 for Rosetta-based physical design (*n* = 4), 0.86 for diffusion-based methods (*n* = 16), 0.86 for hallucination (*n* = 5), and 0.82 for other deep generative models (*n* = 4).

These results are a function of two things. The first is simply that most designed proteins are of the kind that is easiest to fold: short, helical, and with little beta structure [1].

The second is that an idealized sequence is an advantage in its own right. Even the designs longer than 150 residues with substantial beta content reach a median TM-score of 0.845 without an alignment, against 0.343 for the natural targets of the cohort.

Though designed proteins are generally predicted accurately from their sequences alone, transplantation can still improve individual predictions, particularly when the native MSA is unhelpful. Indeed, 47 of the 83 are predicted worse with their own alignment than with none at all, and the transplant has the highest median TM-score of the three conditions, at 0.873 against 0.863 with no alignment and 0.862 with their own (Figure 3A). These medians conceal considerable variation: 49 of the 83 do better with a transplant than with their own alignment, 11 of them by more than 0.10 TM and one—the three-repeat design H10 (8FJF)—by 0.516 TM in this dataset, while the 34 that lose ground lose a median of 0.010 TM. As we show in Section 5, choosing among the three conditions by AlphaFold 3’s own confidence raises the median TM-score to 0.874 and improves 42 of the 83, gaining 3.21 TM across the set against 0.60 TM given up on the proteins where the choice goes wrong. Thus, even for a population that generally needs little evolutionary information, transplantation can substantially improve individual predictions.

## 4 Viral proteins with shallow alignments

Viral genomes are rich in orphan proteins, with one study reporting almost a third of the open reading frames in 1,456 complete viral genomes having no detectable homolog in any other viral genome [29, 30]. We thus assemble a dataset of viral proteins, for which shallow alignments are common. After filtering for release after the AlphaFold 3 training cutoff and for sequence dissimilarity both to previously released proteins and to one another, we obtain a dataset of 37 viral monomers (see Methods). The median MSA depth for these 37 viral proteins is 38 sequences, and 22 of the 37 have 100 sequences or fewer. The size of the dataset reflects the limited number of experimentally resolved viral monomers that pass these filters.

Searching Swiss-Prot for structural donors under the same 20% sequence identity cut-off used above yields a donor for all 37 of the proteins, and transplantation raises the median TM-score against experiment from 0.377 to 0.493, improving 25 of the 37 (*p* = 9.4 *×* 10*^−^*^4^) against a full-MSA ceiling of 0.758 (Figure 3D). The donors reach a median target–donor TM-score of 0.466, with 6 of the 37 at a TM-score of 0.7 or better. Swiss-Prot is not the only database available for viral proteins, and we return to the alternatives below.

An MSA of 100 sequences does not necessarily make a protein an orphan. Table 1 therefore reports transplantation results at several maximal MSA depths. With Swiss-Prot donors, the recovery score rises with depth, from 8% among the 14 targets holding 25 sequences or fewer to 27% across the full set of 37, and the results reach statistical significance only as proteins with deeper alignments are introduced. The six proteins with ten sequences or fewer are too few to interpret, and the figure they return rests on a no-MSA to full-MSA gap small enough that the ratio means little.

**Table 1:** Transplantation into viral targets by own-alignment depth. Each row restricts the 37 viral proteins to those whose own alignment holds no more than the stated number of sequences, and reports median TM-scores against experiment without an MSA, with the transplanted Swiss-Prot donor MSA, and with the target’s own MSA. “Gap closed” is the median recovery score over the subset whose own alignment is worth more than 0.05 TM; it is omitted for the six shallowest targets, where that subset is too small and the ratio unstable. “Improved” counts the targets whose TM-score rose, and *p* is a two-sided Wilcoxon signed-rank test on the paired differences, omitted for the six shallowest targets, which are too few to test. No viral target holds between 51 and 100 sequences, so those two thresholds select the same 22 proteins. The final row gives the same quantities for donors drawn from BFVD rather than Swiss-Prot, over the 31 targets for which BFVD yields a donor; on those same 31 targets the Swiss-Prot transplant reaches a median TM-score of 0.493 and closes 27% of the gap.

| Max. depth | *n* | No MSA | Transplant | Own MSA | Gap closed | Improved | *p* |
|---|---|---|---|---|---|---|---|
| ≤ 10 | 6 | 0.379 | 0.435 | 0.633 | — | 2/6 | — |
| ≤ 25 | 14 | 0.379 | 0.444 | 0.724 | 8% | 7/14 | 0.50 |
| ≤ 50 | 22 | 0.393 | 0.469 | 0.747 | 12% | 12/22 | 0.13 |
| ≤ 100 | 22 | 0.393 | 0.469 | 0.747 | 12% | 12/22 | 0.13 |
| ≤ 250 | 28 | 0.405 | 0.487 | 0.747 | 11% | 16/28 | 0.066 |
| ≤ 1,000 | 33 | 0.382 | 0.483 | 0.734 | 17% | 21/33 | 0.010 |
| all | 37 | 0.377 | 0.493 | 0.758 | 27% | 25/37 | 0.00094 |
| all, BFVD | 31 | 0.376 | 0.532 | 0.779 | 53% | 28/31 | 1.2 × 10<sup>−6</sup> |

Transplantation improves predictions relative to the no-MSA baseline, but improvements over the native alignment are uncommon in this cohort (Figure 3D). A borrowed alignment beat the protein’s own for 4 of the 37, and AlphaFold 3’s confidence failed to rise in any of them. Identifying these cases remains difficult for this cohort, consistent with our previous findings on the limitations of AlphaFold 3’s confidence measures [3, 17].

Swiss-Prot need not be the only source, and for viral proteins it is not the most natural one. Repeating the donor search against the Big Fantastic Viral Database (BFVD) [31], a database of predicted structures for viral proteins, yields a satisfactory donor for 31 of the 37 targets, and those donors are better: across the 31, a BFVD transplant reaches a median TM-score of 0.532 against 0.493 for Swiss-Prot, exceeding it by a median of 0.036 TM and winning in 24 of the 31 cases (*p* = 0.015), with 9 of the 31 reaching a TM-score of 0.7 or better. This holds even though the BFVD donors carry far shallower alignments of their own, a median of 163 sequences against some 9,000 for the Swiss-Prot donors, so a donor that shares the fold is worth more than a donor with a deep alignment. We note that the two databases appeared indistinguishable when donors were screened on global sequence identity, which is a further illustration of the point made in Section 2: how identity is measured governs not only which donor is chosen but which database appears to be the better source.

Finally, as with the cohort, a second Swiss-Prot donor adds nothing. Stacking the next-best admissible hit beneath the first moves their median TM-score to 0.468 and improves 22 of the 35 that have one, with a median paired difference of +0.005 (*p* = 0.66). The other two of the 37 have no admissible second donor, one because no alignment could be generated for it and one because the alignment generated held only the query sequence.

## 5 Choosing between a borrowed alignment and the protein’s own

Across the 346 targets with a donor, pTM selection keeps the native alignment for 299, takes the transplant for 34 and no alignment for 13. Relative to always using the native alignment, it improves 27 targets, degrades 19 and leaves 300 unchanged, raising the median TM-score from 0.871 to 0.875. The gross gain is 2.96 TM against a loss of 0.61 TM. The median matches that attained by an oracle choosing the best of the three, and pTM selection identifies that best model for 297 of the 346 proteins.

On the designed proteins, pTM selection raises the median TM-score from 0.862 to 0.874, against 0.882 for the oracle. It chooses no alignment for 20 of the 83 proteins, their own alignment for 27 and a transplant for 36. Relative to always using the native alignment, 42 improve, 14 are predicted worse and 27 are unchanged, with a gross gain of 3.21 TM against a loss of 0.60 TM. The gains thus come from both omitting an unhelpful alignment and substituting another for it. pTM selection identifies the best model for 40 of the 83 designs.

pTM can distinguish models that differ substantially in accuracy, though its ability to do so varies between proteins. The change in pTM and the change in true accuracy move in the same direction for 306 of the 346 cohort targets. In several cases where the native alignment yields a poor prediction, the confidence gap is wide: within the 351-protein cohort, the designed cysteine protease HC34 (9YP0) gains 0.42 TM alongside 0.24 pTM (Figure 4D), the designed zinc-binding protein ZnO5 (11CY) 0.41 and 0.17, the apixaban-binding design apx1049 (8VEZ) 0.24 and 0.33, and the design N9 (8KCK) 0.27 and 0.28 (Figure 4C). In other cases it misses improvements, pointing the wrong way for both the cyclised H-pilus (9HVC) and the fungal effector AVR_a_10 (8OXK) even though each gains more than 0.14 TM from a borrowed alignment, and it does not identify the improvements over native MSAs in the viral cohort. None of that is particular to transplantation. AlphaFold 3’s confidence measures are known to be unreliable, and we have shown in a previous study that they can be driven apart from accuracy entirely [2, 3, 17, 32]. The effect reported here does not depend on pTM; a better measure of confidence would simply convert more of it into accuracy a user can keep.

**Figure 4:**
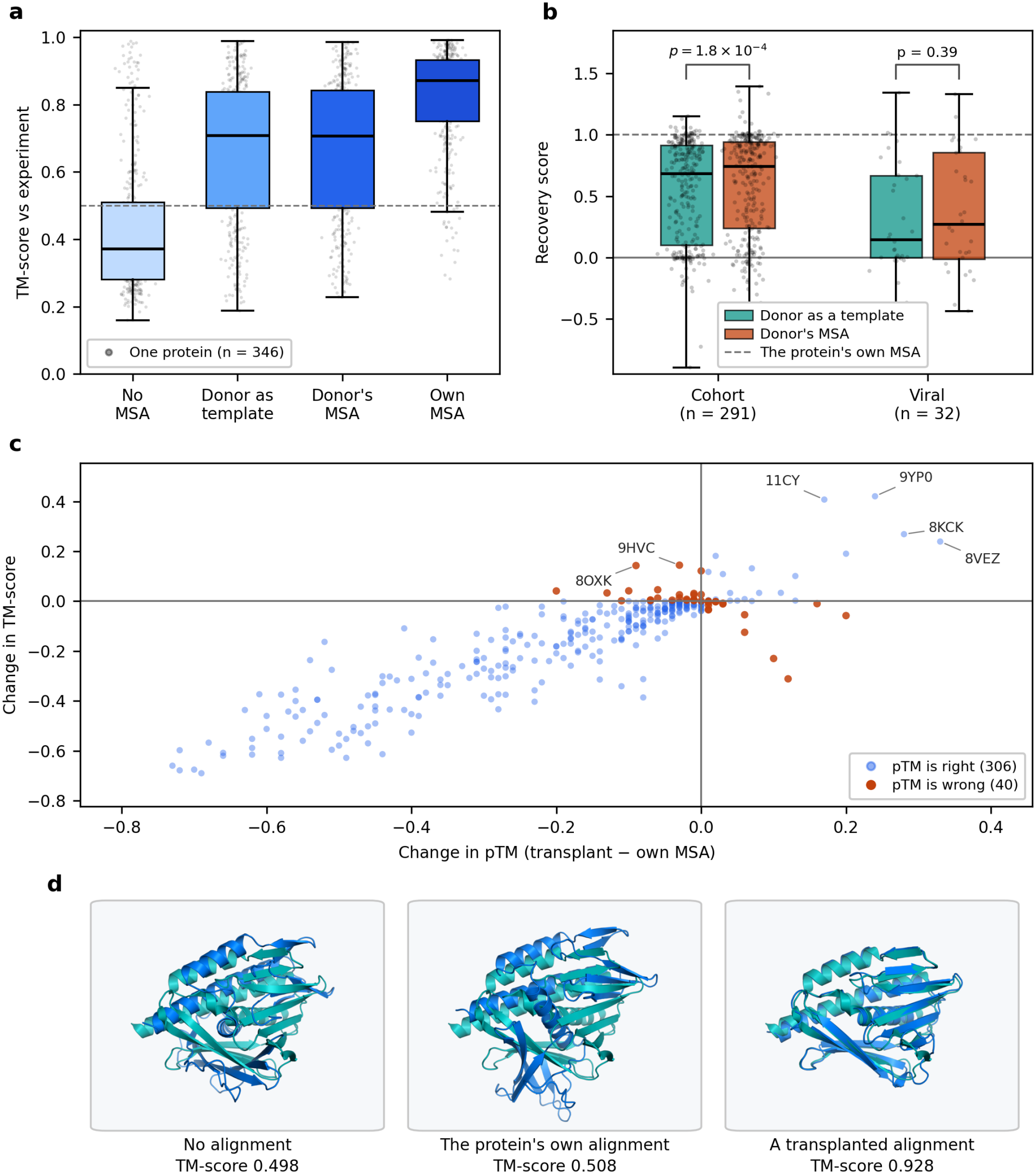
Structural information delivered through coordinates or alignments, and confidence-guided alignment selection. **(a)** TM-scores for the 346 cohort proteins under four conditions: no MSA (median 0.372), donor coordinates supplied as a template (0.708), transplanted donor MSA (0.707), and native MSA (0.871). The dashed line marks TM = 0.5. **(b)** Recovery relative to the no-MSA and native-MSA conditions, defined for proteins whose native MSA improves TM-score by more than 0.05 (291 cohort and 32 viral proteins). Median recovery for templates and transplanted MSAs is 0.683 and 0.744 in the cohort (*p* = 1.8 *×* 10*^−^*^4^), and 0.144 and 0.268 in the viral set with Swiss-Prot donors (*p* = 0.39; two-sided Wilcoxon signed-rank tests). The dashed line marks full recovery. **(c)** Changes in pTM and TM-score upon replacing the native MSA with a transplanted MSA. The two agree in direction for 306 of the 346 proteins. Transplantation improves accuracy for 45 proteins, of which 22 also exhibit increased pTM. **(d)** Experimental (teal) and predicted (blue) structures of the designed cysteine protease HC34 (9YP0), superposed over all residues. TM-scores are 0.498 without an MSA, 0.508 with the native MSA, and 0.928 with the transplanted MSA. Confidence-guided selection (Section 5) retains the transplanted MSA.

## 6 Supplying the donor as a structure rather than an alignment

So far in this study, we have shown that transplanting the portion of a donor’s alignment that falls over a structurally aligned region can recapitulate a global fold in the absence of a protein’s native MSA. In our previous study we concluded from a much smaller set of pairs, which we have extrapolated upon here, that the MSA encodes structure [1]. If this is true, as we suppose it is, then it is not unreasonable to assume that the very donor protein being used to supply the MSA could instead be supplied to AlphaFold 3 as a structural template. So far, we have used no templates whatsoever.

We, therefore, ask a different question: can we remove the MSA entirely, feed in only a structural template of the donor protein used in the analyses above, and thereby recapitulate the global fold? To this end the donor is the same, the identity restriction over the aligned residues is the same, and the register is the same; all of it is the same. What changes is that we supply no MSA of any kind and pass the donor’s mmCIF file instead, with the register serving as the residue correspondence between query and template rather than as the map through which columns are written. These structures are drawn from the AlphaFold Protein Structure Database [20] and are themselves predictions.

What we find is quite interesting. There is no stark difference between the performance of the model when it is given the donor as a structure and when it is given that same donor’s MSA in the aligned register. Across the 346 cohort targets the median TM-score is 0.708 with the template and 0.707 with the transplant, against 0.372 with neither and 0.871 with the target’s own alignment (Figure 4A). Those two medians are indistinguishable, and when paired protein by protein, the transplant is the better of the two for 198 of the 346, by a median of 0.005 TM (*p* = 2.1 *×* 10*^−^*^3^). The recovery score, being normalized to each protein’s own gap, is where the difference does show. Over the 291 targets for which it is defined, a transplant covers a median 0.744 of the distance between no alignment and the native one against 0.683 for the template, and it is the better of the two for 180 of the 291 at a median advantage of 0.023 in recovery (*p* = 1.8 *×* 10*^−^*^4^; Figure 4B). So with the MSA, transplantation does perform significantly better, but only by a small margin, and that margin is consistent rather than large.

More to the point, the two routes succeed and fail on the same proteins. The median absolute difference between their recovery scores is 0.070, and of the 291 targets, 162 cover more than half the distance to the native alignment under both routes while 99 do so under neither; only 21 manage it with the alignment alone and 9 with the template alone. The 99 that fail under both differ from the 162 that succeed under both in precisely the two quantities that governed the transplant in Section 2: their donors share less of the fold, at a median target–donor TM-score of 0.383 against 0.743, and their registers cover less of the target, at 0.694 against 0.855. These two quantities are themselves correlated, and it remains the case that coverage adds nothing once donor similarity is held fixed, so the two should not be read as separate causes. What makes a target hard is in either case a property of the target–donor pair rather than of the route by which the information arrives. Across all 346 targets the two conditions correlate at *ρ* = 0.901 on raw TM-score, though part of that agreement simply reflects the shared difficulty of the target.

The two routes also arrive at similar structural predictions, not merely at similar accuracy. Superposing each target’s two predictions on one another gives a median TM-score of 0.808, higher than the 0.707 either reaches against the experimental structure, though a quarter of targets fall below 0.579. A borrowed alignment and the donor’s coordinates therefore lead the model to much the same place, and more closely than either leads it to the correct one.

The viral targets behave much the same way but from a poorer starting point. Their median TM-score is 0.377 without an alignment, 0.452 with the Swiss-Prot donor as a template, 0.493 with that donor’s MSA, and 0.758 with their own (Figure 3D). Both routes improve upon the no-MSA baseline, the template for 28 of the 37 (*p* = 3.4 *×* 10*^−^*^4^) and the transplant for 25 (*p* = 9.4 *×* 10*^−^*^4^), and neither separates from the other: recovery is 0.144 against 0.268 over the 32 targets for which it is defined, with the transplant better for 18 of them (*p* = 0.39). Here too the routes agree protein by protein, 12 of the 32 covering more than half the distance under both and 19 under neither, with one target managing it under the alignment alone and none under the template alone.

This is quite interesting, as it means that feeding the model a borrowed alignment is equivalent to feeding it the structure that alignment came from. It further supports the notion that AlphaFold 3 reads structure directly from the MSA, since a transplanted alignment does precisely what one would do with a structural template, on the same proteins and to within 0.005 TM in accuracy. The small residual edge the alignment keeps is worth noting in the other direction, as an alignment is evidently not merely a proxy for a set of coordinates, or the two would be interchangeable outright. The two routes also differ in what they require, as a transplant needs no coordinates at inference and a template needs no alignment depth.

## 7 Discussion

The results of this study establish that the structural information AlphaFold 3 reads from an MSA is transferable, and that the extent to which the model depends on this information differs considerably between proteins. The transplantation phenomenon we identified in our previous study is not confined to a small set of structurally aligned proteins, but recurs across a much larger and more diverse population. Over the 291 targets that pass the recovery-score filter, a single well-chosen donor recovers roughly three quarters of the distance between having no alignment at all and having the protein’s own, and a second donor stacked beneath it contributes nothing. Moreover, the alignment of a protein need not always be its own for AlphaFold 3 to recover its structure, nor is a protein’s own alignment necessarily the one from which the model produces its most accurate prediction.

The *de novo* designed proteins are particularly informative. Across the 94 designs, the median alignment depth is eight rows, with ten having none at all, and yet AlphaFold 3 folds them to a median TM-score of 0.858 unaided. Their inclusion in the general cohort accounts for much of the apparent relationship between MSA depth and the ability of the model to fold a protein without an alignment. Although their sequences are new, their folds are generally not, and the accuracy with which AlphaFold 3 predicts them might therefore be attributed to its familiarity with those folds. Yet across the 62 matched pairs, the designed proteins reach a median TM-score of 0.865 without an alignment, against 0.637 for their natural counterparts. Familiarity with a fold alone is thus insufficient to explain the difference. We believe the explanation lies in the sequences themselves. In protein design campaigns, sequences are selected principally, and often exclusively, for their capacity to encode a given structure, while a natural sequence is subject to numerous other selective pressures [33, 34].

That the designed proteins are predicted well in aggregate without MSAs does not mean that individual designs cannot benefit from transplantation. Indeed, the native alignment can be detrimental, and some designs are predicted considerably more accurately with a transplanted alignment. The general cohort conveys a similar result—that even among proteins that already have alignments, there are cases in which a different alignment yields a better structure. Though it does not improve every prediction, transplantation can be extremely helpful in individual cases. Its practical value is, therefore, not confined to filling in for an absent alignment.

Clearly, we see that the availability of a native MSA, the extent to which AlphaFold 3 depends on it, and the extent to which it can be replaced are separate matters. The natural orphans illustrate this distinction particularly well. For the 18 that found a donor, their own alignment is worth a great deal, carrying the median TM-score from 0.423 to 0.827, while transplantation yields a median per-protein change of *−*0.021 TM and improves only 6 of them. For the 42 natural proteins belonging to small but ancient families, transplantation instead raises the median TM-score from 0.306 to 0.540, against 0.772 with their own alignment. Alignment depth alone cannot capture the distinction between these groups.

That the orphans gain nothing is not, however, peculiar to orphanhood. It is the mechanism otherwise established in this study for other protein types, which is that they are given much worse donors. Their donors reach a median target–donor TM-score of 0.360, against 0.492 for the small families and 0.684 for the remainder of the cohort, and only one of the 18 has a donor that reaches a TM-score of 0.5 at all, against 19 of the 42. Their registers are no smaller for this, covering a median 0.770 of the target against 0.722, so what separates the two groups is the similarity of the donor’s fold and not the extent of the register. The single orphan whose donor does share its fold, at a TM-score of 0.741, behaves just as the rest of the cohort does, moving from a TM-score of 0.251 without an alignment to 0.521 with a transplant against 0.556 with its own. A protein with no detectable sequence relatives, it appears, also tends to have no close structural analogue among the predicted structures of the proteins that do have them, and it is the second absence rather than the first that denies it a useful transplant.

The viral cohort shows a similar pattern. With donors from Swiss-Prot, the median recovery score is 27%, against 74% for the general cohort, and those donors share little of their targets’ structure, at a median TM-score of 0.466. Searching BFVD, a database built for viral proteins, roughly doubles the recovery to 53%. What limits a transplant is therefore the availability of a donor that shares the target’s fold.

The ability to recognize the more accurate of several predictions remains important to the practical use of transplantation. The confidence-based choice already improves individual predictions, particularly among designed proteins, but pTM does not always discriminate between the models correctly. Improvements to confidence metrics would make it possible to retain more of the gains that transplantation affords. It remains to be seen how these results extend to multimers, as protein interactions are critical to biophysical processes and monomers are merely their subunits [35, 36].

There is also a computational benefit to reusing existing alignments. Retrieving a donor, timed as the CPU consumed by ProstT5 and Foldseek across all 351 cohort targets, cost 21 CPU-seconds per target, against roughly 2.6 core-hours to build one alignment with AlphaFold 3’s data pipeline—about twenty minutes on eight cores—estimated as the core-time those jobs held divided by the alignments they produced. Retrieval is thus cheaper by some four hundred fold. This assumes the donor’s alignment already exists and need only be fetched, for instance from OpenProteinSet [37], which should be fast on solid-state storage.

The broader significance of this result, however, bears on what AlphaFold 3 reads from an MSA. As we stated in our previous paper—and here show to be a recurring phenomenon rather than an isolated one—AlphaFold reads structure directly from the alignment, and our understanding of what the MSA contributes has been wrong. It need not be reading the query’s own evolutionary history, which is absent from the transplanted alignment. It is reading a description of a fold. Supplying the same donor to the model as a structural template, with no alignment of any kind, makes the point clearer: the transplanted MSA and the template lead the model to much the same structure, at a median TM-score of 0.808 to one another against the 0.707 either reaches against the experiment, so what a transplanted alignment delivers is what a set of coordinates delivers, and the alignment is evidently serving as a carrier of structure rather than of homology. As we showed previously, the speed with which the model arrives at a structural prediction when provided an MSA further suggests that, in these cases, the model is recognizing structural descriptions and rendering them in accordance with the query sequence, rather than deriving those structures from biophysical principles [32]. If we intend to have models that can reason and extrapolate beyond the structures they have already seen, this distinction must be confronted.

Regardless of the practical benefits of transplantation, this work sheds light once again on the fact that protein structure prediction as originally envisioned—given any sequence, regardless of its evolutionary history and of whether its fold has been seen before, one can predict the exact tertiary structure—has yet to be accomplished. Proteins built of several domains are a particular difficulty in this respect, since a prediction can be right about each domain in isolation and wrong about how they are arranged. For the sake of therapeutic design, biosecurity, and the basic science, there is much yet to do [27, 38, 39, 40, 41, 42, 43, 44, 45].

## 8 Methods

### 8.1 Cohort construction

Targets were drawn from PDB entries released after AlphaFold 3’s training cutoff of September 30th, 2021, restricted to monomeric proteins, resolved at better than 3.0 Å. Each candidate was searched against the pre-cutoff PDB with MMseqs2 [46] at 40% sequence identity and 50% coverage (--min-seq-id 0.4 -c 0.5 --cov-mode 0), and any candidate with a hit was discarded, so that no target closely resembles a sequence the model could have been trained on. Surviving candidates were clustered by fold and one representative taken from each cluster, so that no two targets are structurally redundant with one another. This yielded 351 targets.

The cohort was not selected for evolutionary orphanhood, and most of its members are not orphans.

### 8.2 Designed and viral datasets

Ninety-four *de novo* designed proteins with resolved experimental structures were collected from the PDB subject to the same release-date and sequence-dissimilarity filters as the cohort. Thirty-three of them also appear in the 351-protein cohort, and account for 33 of the 41 designs identified there.

Thirty-seven viral monomers were collected from the PDB, again after filtering for release after the training cutoff, for sequence dissimilarity to previously released proteins, and for overlap with the other datasets used here. The size of this set reflects the limited number of experimentally resolved viral monomers that pass these filters.

### 8.3 Evolutionary antecedents: UniProt hits and taxonomic span

Alignment depth counts near-identical sequences separately and says nothing about where they come from, so we derived two further quantities from each target’s own alignment.

Every row of an AlphaFold 3 unpaired alignment records its source database, and we counted the UniRef90, MGnify and other rows separately, treating rows matching the target at 95% identity over 80% of its length as the target’s own entry rather than as a relative. A target with no remaining UniRef90 rows was classed an orphan, following the definition of an orphan as a protein with no detectable hits to other proteins in UniProt [21, 22, 23].

For taxonomy, we took the NCBI taxon from each UniRef90 hit’s TaxID field, which records the common taxon of that cluster, and placed the hits on the NCBI taxonomic tree. We then asked how narrow a range of organisms a target’s relatives cover. Working up from species through genus, family and so on, we found the lowest rank at which a single taxon holds at least 90% of the hits. Where that rank is species or genus, almost all of a target’s relatives sit in one small corner of the tree, and we classed the target an orphan as well, since it has relatives across only a narrow range of organisms even where its alignment is not shallow.

### 8.4 Sequence-based Foldseek Search

Donor proteins were retrieved without any known structure of the target protein. The target’s amino-acid sequence was passed to foldseek easy-search with –prostt5-model, so that Foldseek itself translates the sequence into its twenty-state 3Di alphabet with ProstT5 [14] and searches the resulting string against 3Di strings computed from the predicted structures of the reference database [13]. Searches used Foldseek’s default 3Di+amino-acid local Smith–Waterman alignment (–alignment-type 2), an E-value threshold of 10 and at most 1,000 hits per query [13].

A hit was admissible as a donor only if its alignment spanned at least 30 residues and its sequence identity to the target was at most 0.2. That identity may be computed in either of two ways, and the choice between them is consequential. The first, which we adopt throughout except where noted, is Foldseek’s fident, the fraction of identical residues among the aligned pairs of the local 3Di+amino-acid alignment, so that identity is measured over exactly those residues whose columns a transplant writes. The second is the identity of a global Needleman–Wunsch re-alignment of the two full sequences, which measures identity everywhere, including over the stretches that the register never touches [13, 47].

We screen on the first because the purpose of the cut is to prevent a transplant from copying columns out of a close sequence homologue at the positions where it copies them at all, and because identity computed over a global re-alignment rises with the length of the alignment, so that screening on it systematically discards the donors that cover most of the target (Section 2). A hit whose identity could not be computed was rejected.

The designed dataset of Section 3 was screened on the global measure instead. A search from sequence alone yields no TM-score, since the target has no coordinates, so structural similarity was not a selection criterion; it was measured afterwards as a diagnostic. The highest-ranked admissible hit in Foldseek’s own ordering of the search output was taken as the donor, and the register was read directly from its alignment. Neither the fraction of the target that the alignment covers nor any property of the donor’s own MSA enters this choice. The second donor of Section 2 is the next-best admissible hit in the same search.

### 8.5 Identifying designed proteins within the cohort

Designed proteins were identified in two steps. First, we took the structural classification recorded in each PDB entry’s struct_keywords.pdbx_keywords field, which is supplied by the depositor and curated by the PDB, and flagged the 39 entries naming DE NOVO PROTEIN. Second, because that classification is not applied uniformly, we swept the cohort for entries whose source organism is “synthetic construct” (NCBI taxon 32630). Thirty-eight of the 351 targets are so deposited, of which 36 were already flagged; the remaining two were inspected individually and are both designs that the classification missed. Forty-one of the 351 cohort targets are therefore designs, and all 41 found a donor.

We did not use entry titles or molecule names as the criterion. Only 30 of the 41 designs describe themselves as designed in their title, and molecule names for designed proteins are frequently internal identifiers carrying no indication of origin. Three of the 39 keyword-classified designs are deposited under a natural source organism rather than as synthetic constructs, so neither signal is sufficient alone.

### 8.6 MSA transplantation

The donor’s own MSA was generated with AlphaFold 3’s data pipeline and written onto the target according to their register. Each donor column was placed at the target residue the register assigns to it, and target columns with no counterpart were filled with gaps across every row. The target’s own sequence was retained as the query row, so the input presented to the model describes the target’s sequence throughout and differs from an ordinary input only in the rows beneath it. Templates were disabled in this condition and in every other except the template arm described below.

### 8.7 Multiple donors

The second donor is the next-best admissible hit in the same search as the first, screened on exactly the criterion applied to that first donor: an identity to the target of at most 0.2 over the structurally aligned residues, and an alignment spanning at least 30 residues. The same rule is used for the cohort and for the viral targets. The two donor alignments are then stacked, such that the first donor’s rows occupy the first *m* rows beneath the query and the second donor’s the following *n*. Each donor’s columns are placed according to its own register, so a target residue paired with a residue in both donors receives columns from both. Where only one donor is paired with that residue, the other donor’s rows are gapped there. A target with no admissible second donor is excluded from the comparison rather than folded with one donor twice.

### 8.8 An alternative donor database

For the viral targets we repeated the donor search against the Big Fantastic Viral Database [31] in place of Swiss-Prot, screening hits on exactly the same criterion and reading the donor and the register in the same way. This is an alternative source for the first donor rather than a second donor, and the two sources are never combined in a single input.

### 8.9 AlphaFold 3 settings

All predictions were made with AlphaFold 3 [4], using a single model seed (modelSeeds:[1]) and a single diffusion sample per target, with no recycling (--num_recycles=0; AlphaFold 3 computes num_iter = num_recycles + 1, so this is a single pass through the network), following the protocol of our previous study [2, 1]. Every comparison reported here is paired within that protocol, each target being folded under all conditions at identical settings. Templates were disabled (templates:[]) in every condition but the template arm of Section 6, so that in all other conditions the alignment was the only source of structural information available to the model. The target’s own sequence was the query row in every condition. The native condition used AlphaFold 3’s data-pipeline output as produced; transplanted alignments carry only the donor’s unpaired alignment, and the no-alignment condition carries none.

### 8.10 Supplying the donor as a template

In the template arm the same donor is given to the model as coordinates rather than as an alignment. The donor’s structure was taken from the AlphaFold Protein Structure Database [20] as a full-atom mmCIF, reduced to its single polymer chain and retaining the revision date that AlphaFold 3 requires of a template. It was supplied in the model’s template field together with the register, whose target and donor residue indices become the queryIndices and templateIndices of the query-to-template map, so that the residue pairs that would have carried the donor’s columns instead carry the correspondence to its coordinates. No MSA of any kind was supplied in this condition. Each input was built by copying the no-alignment input for that target and adding only the template block, and we verified that stripping that block again reproduces the no-alignment input exactly, so that the two conditions differ in nothing else. These donor structures are predictions rather than experimental structures, and the arm should be read accordingly.

### 8.11 Scoring, recovery score, and confidence-based selection

All structural predictions were compared against the experimental structure with TM-align [12, 48]. For a target folded with no alignment, with its own alignment, and under some condition *c* that supplies structural information from a donor—a transplanted alignment, or the donor as a template—the recovery score is:

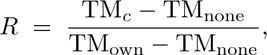

the fraction of the distance between folding the target without any alignment and folding it with its own that the condition covers. A value of zero means it achieved nothing beyond the no-alignment baseline and a value of one means it matched the target’s own alignment. Unless stated otherwise, a recovery score in this paper is that of the transplanted alignment. It is computed only where the denominator exceeds 0.05 TM, since it is unstable as the denominator approaches zero.

pTM selection keeps, for each target, whichever of the three predictions—no alignment, the target’s own alignment, the transplant—carries the highest pTM. Because AlphaFold 3 reports pTM to two decimal places, ties are common, and a tie is resolved in favor of the target’s own alignment, so that the procedure departs from the default only when the confidence gives a strict reason to. No quantity derived from the experimental structure enters the choice.

### 8.12 Statistical analysis

Every comparison between two conditions in this study is paired, with the same protein folded under both conditions, and we test the per-protein differences with a two-sided Wilcoxon signed-rank test [49].

Some proteins return an identical TM-score under both conditions. Since these convey nothing about which condition is better, we exclude them from the test and from the counts. This is why a count of improved proteins sometimes has a denominator one or two short of the size of the group.

A gain in TM-score, where we report one, is the median of the per-protein differences rather than the difference between the two group medians. The two diverge when proteins within a group respond unevenly, and the per-protein figure is the one that describes what happens to a typical protein.

Correlations are Spearman rank correlations, tested against the *t* distribution with *n −* 2 degrees of freedom [50, 51].

## Acknowledgments

This research was supported in part by a gift from the Parker H. Petit AI-Driven Drug Discovery Initiative and grant GM-118039 from the National Institute of General Medical Sciences of the National Institutes of Health.

We thank Jessica Forness for proofreading and polishing this manuscript.

## 9 Data and Code Availability

The code and data needed to reproduce the analyses in this study are available at https://github.com/Jfeldman34/AlphaInterp.

